# Bootstrapping methods for GRN inference

**DOI:** 10.64898/2026.12.17.774853

**Authors:** Daniel Morgan, Erik L.L. Sonnhammer

## Abstract

Gene regulatory network (GRN) inference provides critical insights into the transcriptional mechanisms governing cellular processes. While numerous inference algorithms have been developed – ranging from simple linear regression models to pipeline frameworks – many methods suffer from high variability and sensitivity to noise, and do not provide confidence estimates. This chapter explores how bootstrapping and stability selection techniques enhance the reliability of GRN predictions. By repeatedly resampling data across conditions and perturbations, bootstrapping frameworks such as TIGRESS and NestBoot assess link stability, control the false discovery rate, and eliminate spurious regulatory interactions. We explain the theoretical foundations and demonstrate practical benchmarking of these methods using the pyGS package. The examples show how integrating bootstrapping into GRN inference protocols can yield reliable GRNs from noisy biological datasets.

## 1. Introduction

This chapter shows how bootstrapping can be applied to GRN inference in order to produce more reliable GRNs. A number of bootstrap or sampling based algorithms have been developed as general variable selection methods, including Bolasso [1], Random Lasso [2], and Stability Selection [3], to provide reliable inferences. These principles have been employed by GRN inference methods such as TIGRESS [4], BINCO [5], NestBoot [6], and BETS [7]. This approach provides a blueprint for arriving at a reliable consensus among networks inferred by the same method, just as comparing networks inferred by different methods would allow for overlap to be drawn from the intersection of shared links.

The basic principle is fairly straightforward – for instance the early Bolasso approach runs LASSO separately on a number of bootstrap replicates of the dataset and keeps only the variables that are selected in every one of them, that is, the intersection of the selected sets. A less strict variant keeps variables selected in a large fraction of replicates rather than all of them, which trades some of the stringency for sensitivity. This makes Bolasso a simple and direct example of using bootstrap consistency to filter the output of a regularized regression.

Random Lasso and BINCO target high-dimensional settings in which genes far outnumber samples and many regulators are strongly correlated, a situation where the ordinary LASSO tends to pick only one of a group of correlated regulators. BINCO uses Gaussian Graphical Models to construct GRNs. Regularization is widely used in this area but finding the right amount of regularization is difficult in an unsupervised setting, where criteria such as BIC or cross-validation often work poorly. Instead of tuning a regularization parameter, BINCO infers the network by directly controlling the false discovery rate (FDR) of the selected edges. It first calculates an edge selection frequency for each candidate edge via model aggregation over bootstrap samples. It then fits a mixture model to the distribution of these selection frequencies to estimate the FDR, so that edges can be selected at a chosen FDR level.

TIGRESS casts the search for the regulators of each target gene as a sparse linear regression problem solved with least angle regression (LARS). It applies Stability Selection, repeatedly subsampling the data and randomly rescaling the regularization penalty applied to each candidate regulator. Each link is then scored by how often it is selected across subsamples and along the regularization path, which makes the ranking of links much less sensitive to the choice of a single regularization parameter.

NestBoot, like TIGRESS and BINCO, scores each candidate edge by how consistently it is recovered across resampled datasets. The three methods differ in how they turn these scores into a GRN. TIGRESS ranks edges by their selection frequency under stability selection, and BINCO estimates the FDR by fitting a mixture model to the distribution of edge selection frequencies. NestBoot instead derives the threshold from a null model: the bootstrap support distribution obtained from shuffled data, which allows a threshold to be chosen for a wanted FDR without assuming a parametric form for the selection frequencies. To do this, it uses a nested bootstrap scheme that separately quantifies different sources of uncertainty. An inner bootstrap loop estimates the bootstrap support of each edge, and an outer loop resamples these bootstrap runs to estimate the stability of the inferred bootstrap GRNs. This gives a more nuanced uncertainty quantification than simpler bootstrap schemes, though at an increased computational cost. Whereas TIGRESS is tied to LARS-based regression and BINCO to regularized graphical models, NestBoot is method-agnostic, and in principle any primary GRN inference method can be used.

Some commonly used primary GRN inference methods that may be used by NestBoot include: Least squares, ARACNe [8], CLR [9], BC3NET [10], LASSO, Ridge regression, ElasticNet, Z-score [11], GENIE3 [12], PLSNET [13], and PANDA [14]. However, since the nested scheme can require thousands of inference runs, fast methods such as Least Squares or Z-score are the most practical.

Whereas the methods above use resampling to select edges, the Network Stability Indicators (NetSI) [15] use it to evaluate how reliable an inferred network is. Without a gold standard, accuracy cannot be assessed, and stability under data resampling then serves as a rule of thumb for reliability. NetSI is method-agnostic: networks are inferred on the full dataset and on resampled subsets, and four indicators quantify the stability of the network and the variability of edges

This chapter describes TIGRESS and NestBoot, including theoretical foundations, practical implementations, and applications in GRN inference. Case studies demonstrate the use of these methods in real-world and simulated data scenarios. In this chapter you will learn to apply algorithms for inferring networks from biological data and for gaining confidence in those inferred links.

Despite these strengths, limitations exist. Bootstrapping increases confidence in inferred networks but experimental validation is still required to confirm biological accuracy. Additionally, computational costs can be high for large datasets, calling for a balance between the extent of stability testing and runtime. Future work includes improving scalability through parallel computing or algorithmic updates.

## 2. Materials

pyGS provides a unified Python framework designed for scalable GRN inference and robust stability assessment. Building directly upon the concepts of resampling and FDR control discussed above, pyGS implements standard inference algorithms, NestBoot workflows, and comparative benchmarking to help researchers derive reliable, biologically meaningful networks from noisy data. It offers an efficient and simple to use Python version of these capabilities as originally implemented in the GeneSPIDER Matlab package.

Requirements for this chapter:

- Python
- uv - see https://docs.astral.sh/uv/getting-started/installation/
- pyGS source code https://github.com/dcolinmorgan/pyGS
- pyGS documentation https://deepwiki.com/dcolinmorgan/pyGS
- Processor: Multi-core CPU (Intel Core i5 or equivalent)
- RAM: 16 GB

-

## 3. Methods

### 3.1 Network Inference and Stability Assessment

Measure is taken of gene expression under various conditions and fed into GRN inference algorithms that return an adjacency matrix. The steady-state relationship between gene perturbations and the resulting gene expression changes can be described by a linear time-invariant system:

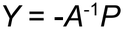

where *Y* is the gene expression matrix including noise, *P* is the perturbation design matrix, and *A* is the GRN [16–18]. This adjacency matrix can be signed, indicating activation or suppression of the target, or unsigned. The leftmost matrix in **Figure 1** represents the expression levels of five genes *i* measured across various experimental conditions *j*. These conditions may include diverse cell types, environmental growth conditions, or targeted perturbations, such as knocking down the expression of individual genes. For instance, gene A’s expression (column 1) is measured under the knockdown of gene A, B, C, D, and E in rows 1-5, and so forth.

**Figure 1.**
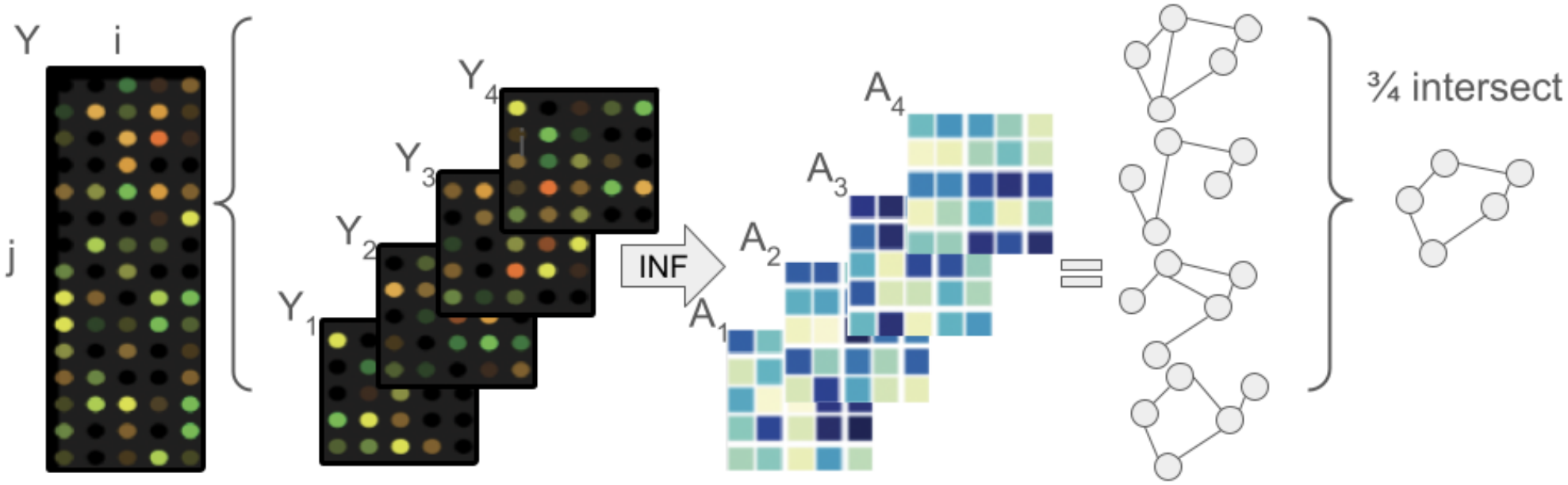
Process of subsetting datasets for bootstrapping and inferring GRNs. An example of subsampling into four datasets Y_1_-Y_4_, each generating a GRN A_1_-A_4_ that reflect relationships inherent to the underlying complete dataset, where strong relationships are more frequent in the subsampled GRNs. Here, links between genes are kept in the consensus GRN if present in at least three of the four GRNs.

Variability and noise inherent in the measurements and inference can be characterized under various combinations by sampling across conditions, so their effect can be calculated serially, highlighting signals otherwise quashed under certain combinations. Subsampling allows for robust inference of the underlying relationships, yielding an adjacency matrix of relationships for each subsampled dataset. Comparison aids in identifying commonalities and differences across the resulting networks, essential for evaluating the stability and reliability of GRN inference methods.

Similarity metrics can be employed to assess these networks using distance metrics such as cosine similarity, intersection, or partial non-overlapping counts. Partial overlap or intersection offers a simple method for evaluating structural consistency. Let *G1,G2,…,Gk* represent the adjacency matrices of k GRNs inferred from subsampled datasets. Each *Gt*, for *t* between 1 and k, is an *N×N* matrix, where *N* is the number of genes, and the entry *Gt[i,j]* represents the presence (or weight) of an edge between gene *i* and gene *j* in the *t*-th network.

We define the **consensus adjacency matrix** *G*_*c*_ with entries:

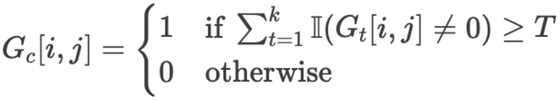

Where *G*_*t*_*[i,j]* ≠0 is an indicator function that equals 1 if there is an edge between i and j in the *t*-th network, and 0 otherwise. The sum of this counts the number of networks in which the edge *i,j* is present. *T* is the threshold for partial overlap, representing the minimum number of networks in which the edge must appear for it to be included in the consensus network. For each pair of genes *i,j* the formula checks how many networks among *G*_*1*_,*G*_*2*_ *…* ,*G*_k_ contain the edge i,j. If this count meets or exceeds the threshold *T*, the edge is included in the consensus matrix *G*_*c*_.

### 3.2 Bootstrap analysis with the NestBoot framework

Non-deterministic inference methods can yield varying network structures across independent runs on the same input data, and running serial calculations for comparison provides a direct empirical measure of internal inconsistency. However, the level of bootstrap support does not directly translate into an estimate of how reproducible the bootstrapping process is, which is a vital aspect of the reliability assessment. In order to assess reproducibility, the NestBoot framework also bootstraps complete bootstrap runs, and this is referred to as the outer loop.

**Figure 2** shows the detailed output in terms of bootstrap and overlap distributions of such an analysis, where the NestBoot was applied for nested bootstrapping of LASSO, run 100,000 times and binned into 100 groups of 1000 bootstraps. The example is taken from the online resource https://dcolin.shinyapps.io/cancergrn/, In this way we obtain frequencies of link occurrence within and across bins, as well as overlap (intersection) of links between bins. Looking at overlap and frequency helps to assess stability of the regression algorithm.

**Figure 2.**
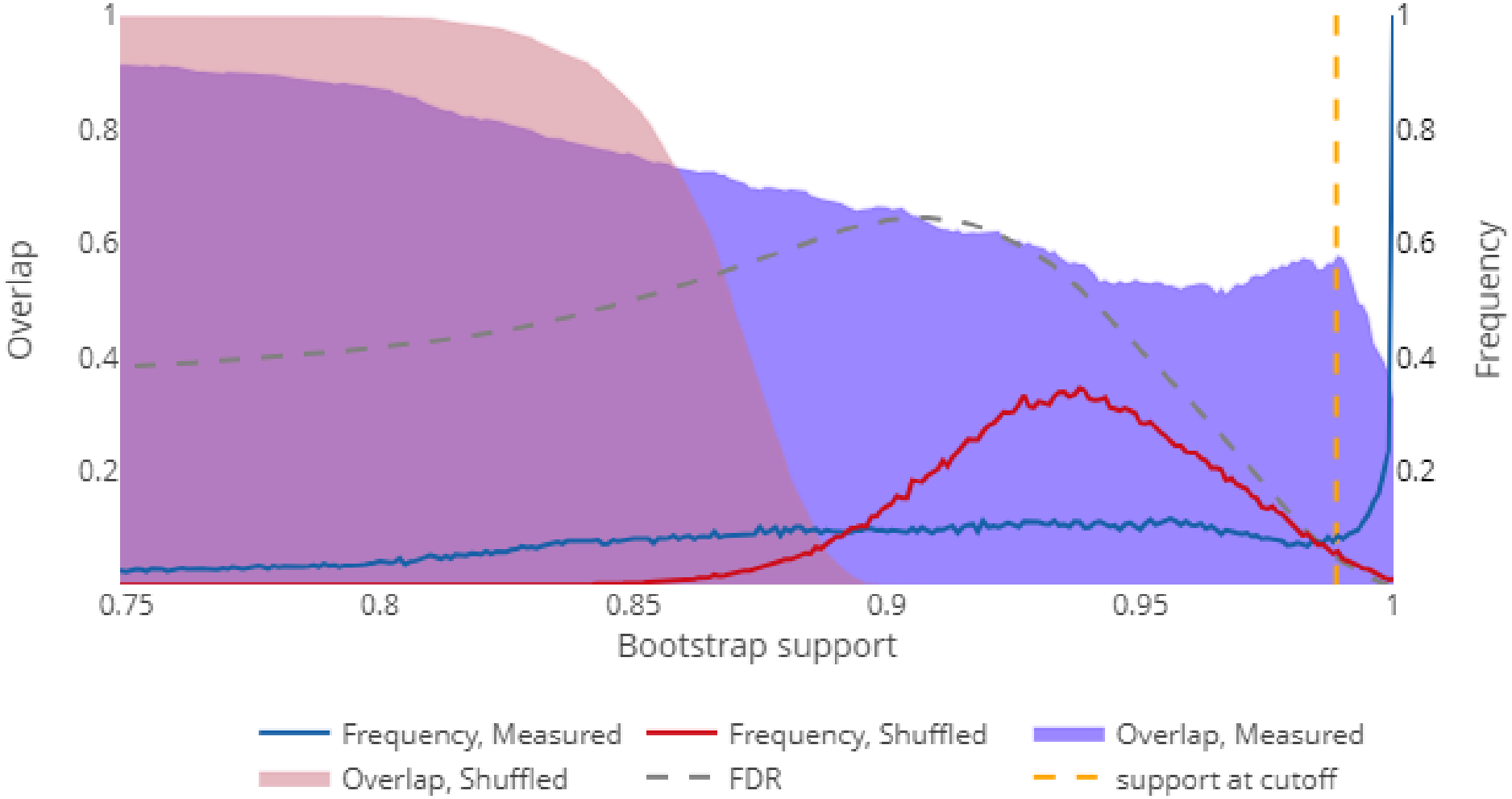
NestBoot output distributions. The GRN overlap (colored areas) is the intersection of links in the bootstrap runs divided by their union (left y axis). The frequency of consensus links in bootstrap GRNs are shown as curves (right y axis). The vertical dashed line marks the bootstrap support required for the user-defined FDR cutoff (here 5%) for link inclusion, i.e. links need to exceed this bootstrap support to be included in the final GRN. The blue line depicts link frequency as a function of bootstrap support when using the original measured data, and the red line when using it after shuffling. Image from https://dcolin.shinyapps.io/cancergrn/, LASSO GRN number 15.

Comparison of the inferred GRN against a GRN inferred on shuffled data allows the creation of a null hypothesis against which to measure FDR. For this, the right tail areas under the measured and shuffled curves are measured at varying bootstrap support levels, and a joint cutoff is found at which the tail area under the shuffled curve equals the fraction of the tail area under the measured curve that equals the wanted FDR, see **Figure 2**. This cutoff is then enforced to constrain the links returned and thereby to control the FDR, increasing the overall confidence despite inherent technical and biological noise.

### 3.3 Bootstrapped GRN inference with TIGRESS

TIGRESS formulates GRN inference as a sparse regression problem, using LARS as a feature selection tool run repeatedly under stability selection to identify transcription factor and target gene interactions. TIGRESS infers gene regulatory networks by tuning parameters such as LARS step size and stability selection criteria to improve the model’s performance for various settings.

Stability selection enhances the reliability of feature selection methods like LARS by reducing instability caused by correlated features or noise in the data. It involves repeatedly applying LARS on multiple randomly sampled subsets using randomly rescaled regularization penalties. The stability score for each feature is the proportion of times it was selected across all runs. To evaluate TIGRESS we here benchmark it against LSCO and LASSO [18], with and without bootstrapping using NestBoot. TIGRESS already bootstraps through stability selection, so it is scored on its own only. All of these methods can be run using the pyGS package. To install and start pyGS, run at the command line prompt:

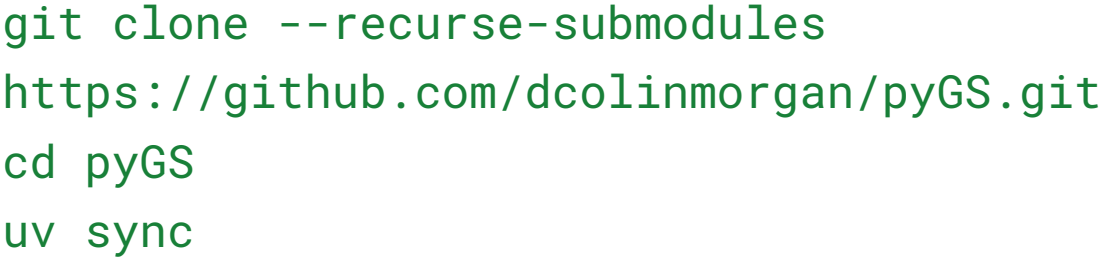

To run TIGRESS and compare it to LSCO and LASSO (with and without NestBoot) for 3 SNR levels and 3 network topologies, run at the command line prompt:

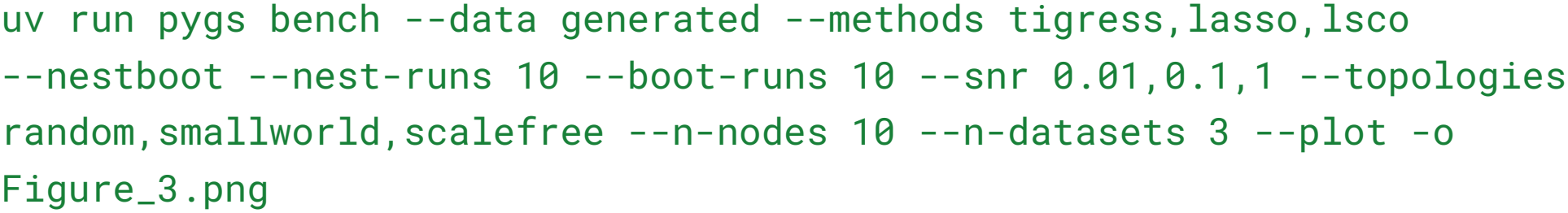

Explanation of options:

- `--data generated` creates paired GRNs and datasets on the fly via user specs
- `--methods` tigress,lasso,lsco used in this specific benchmark example
- `--nestboot` turns on a comparison mode. For every dataset and method it runs both plain and NestBoot variants (NestBoot is skipped for TIGRESS)
- `--nest-runs --boot-runs` set the outer and inner loop counts of NestBoot `--snr` SNR level(s) of datasets used for inference
- `--topologies` topologies of the ground truth synthetic GRN
- `--n-nodes` selects the number of genes
- `--n-datasets` selects the number of repeated runs per parameter combination
- `--fdr 0.05 (default)`selects the False Discovery Rate cutoff
- `--plot` produces a graphic output with boxplots
- `-o` output file

The output of this run is shown in **Figure 3**. At the highest noise level SNR=0.01 TIGRESS and plain LSCO and LASSO perform close to random prediction (AUROC=0.5), but NestBoot boosts the latter two methods by up to 15 percentage points. Reducing the noise to SNR=0.1 generally improves the performance of all methods, and here TIGRESS performs on par with NestBooted LSCO and LASSO with an AUROC around 0.65. At the lowest noise level SNR=1 the picture is different, as TIGRESS does not further improve but the perturbation-based methods LSCO and LASSO obtain AUROC scores close to 1, and max F1 / MCC scores above 0.9. This divergent behaviour may be related to the fact that TIGRESS does not use the perturbation design as input, as well as properties of the benchmark data that were generated by a linear model.

**Figure 3.**
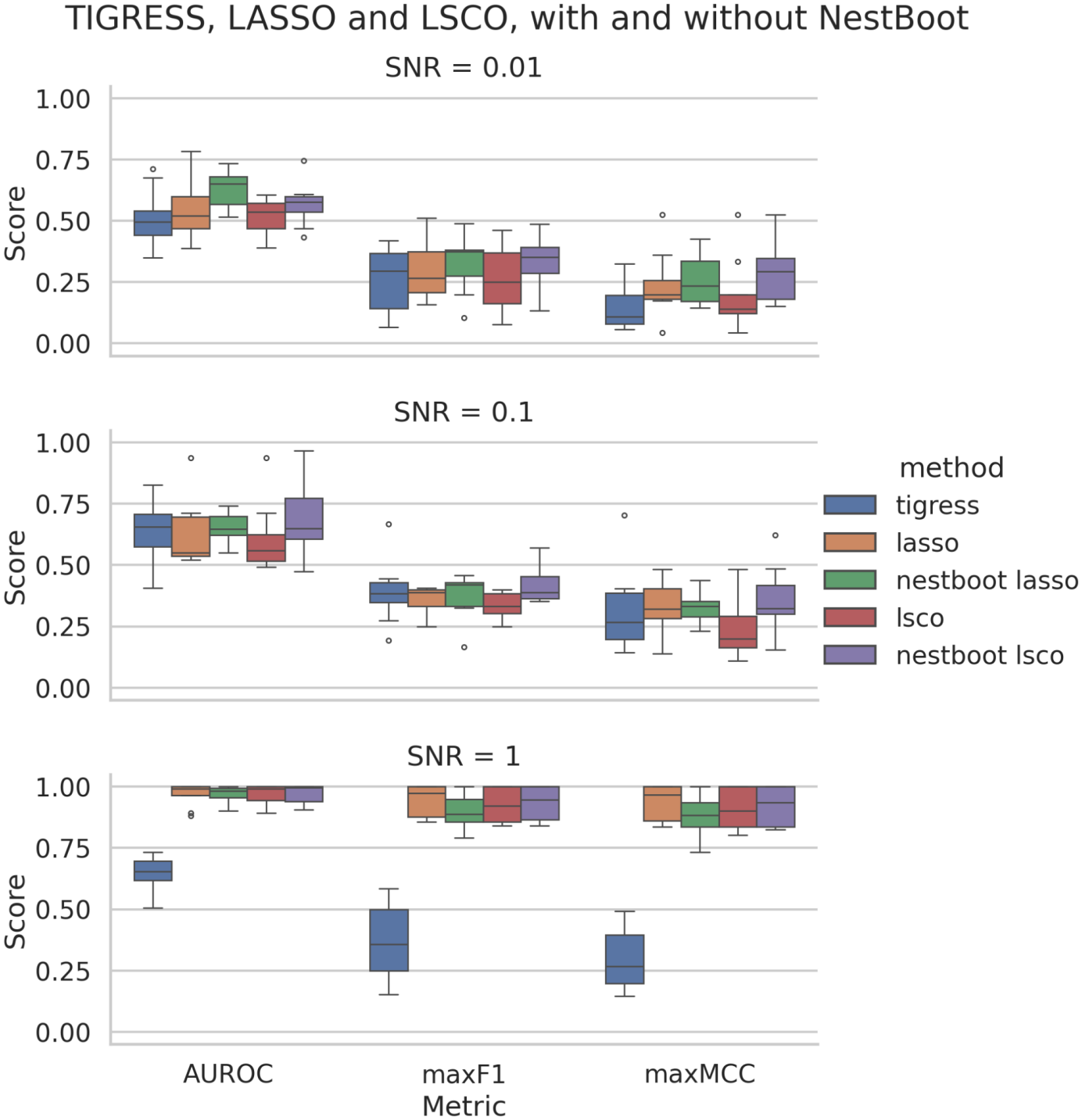
Benchmark of TIGRESS compared to LASSO, LSCO with and without NestBoot. GRN inference performance comparison showing AUROC max F1, and max MCC for three SNR levels (SNR = 0.01 is high noise; SNR = 1.0 is low noise). LASSO and LSCO were run both without and with NestBoot (10 runs of 10 bootstraps). The benchmark was run across 9 GRNs for each SNR level: 3 GRNs for each of 3 different network topologies (random, smallworld, scalefree), for 10 genes. For comparison, randomized datasets were also used.

Overall, NestBoot improved AUROC, max F1, and MCC in most cases when noise is high.

### 3.4 Benchmarking a GRN Inference method panel with NestBoot

pyGS has built-in functions for standard synthetic benchmarks drawn from the GeneSPIDER repository, where inference methods are grouped into three tiers – fast, medium, slow according to the computational cost of the method. As an example of running such a benchmark, run on the command line:

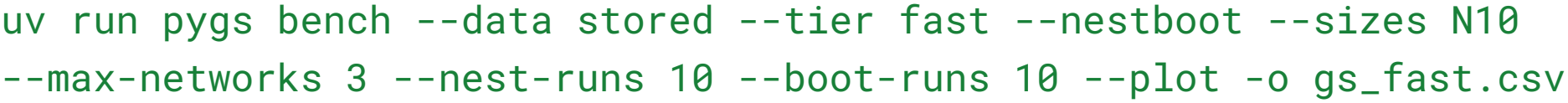

Explanation of options:

- `--data stored` pulls data from bitbucket, stored from 2017 GeneSPIDER publication
- `--tier fast` picks a list of methods from the `TIERS` dict in `genespider.py. fast` is lasso, lsco, elastic_net, ridge, partial_correlation, clr, genie3 and neighborhood_selection. The other tiers are `medium, slow` and `scenicplus`.
- `--nestboot` turns on a comparison mode.
- `--sizes N10` selects the number of genes.
- `--max-networks 3` selects the number of networks per size and SNR level.
- Other options:
- `--nest-runs 10 --boot-runs 10` set the outer and inner loop counts of NestBoot.
- `--fdr 0.05, --seed 42, --timeout 60 (default)` set False Discovery Rate cutoff, seed value, and timeout in seconds.

This creates the output files gs_fast.csv, gs_fast.json, and a folder gs_fast_runs/ of the raw benchmark results. The plot gs_fast.png shows the distributions of AUROC, max F1, and max MCC scores for original and NestBoot runs across the different datasets of the benchmark, see **Figure 4B**. To generate tabular output of the benchmark results, run on the command line:

**Figure 4.**
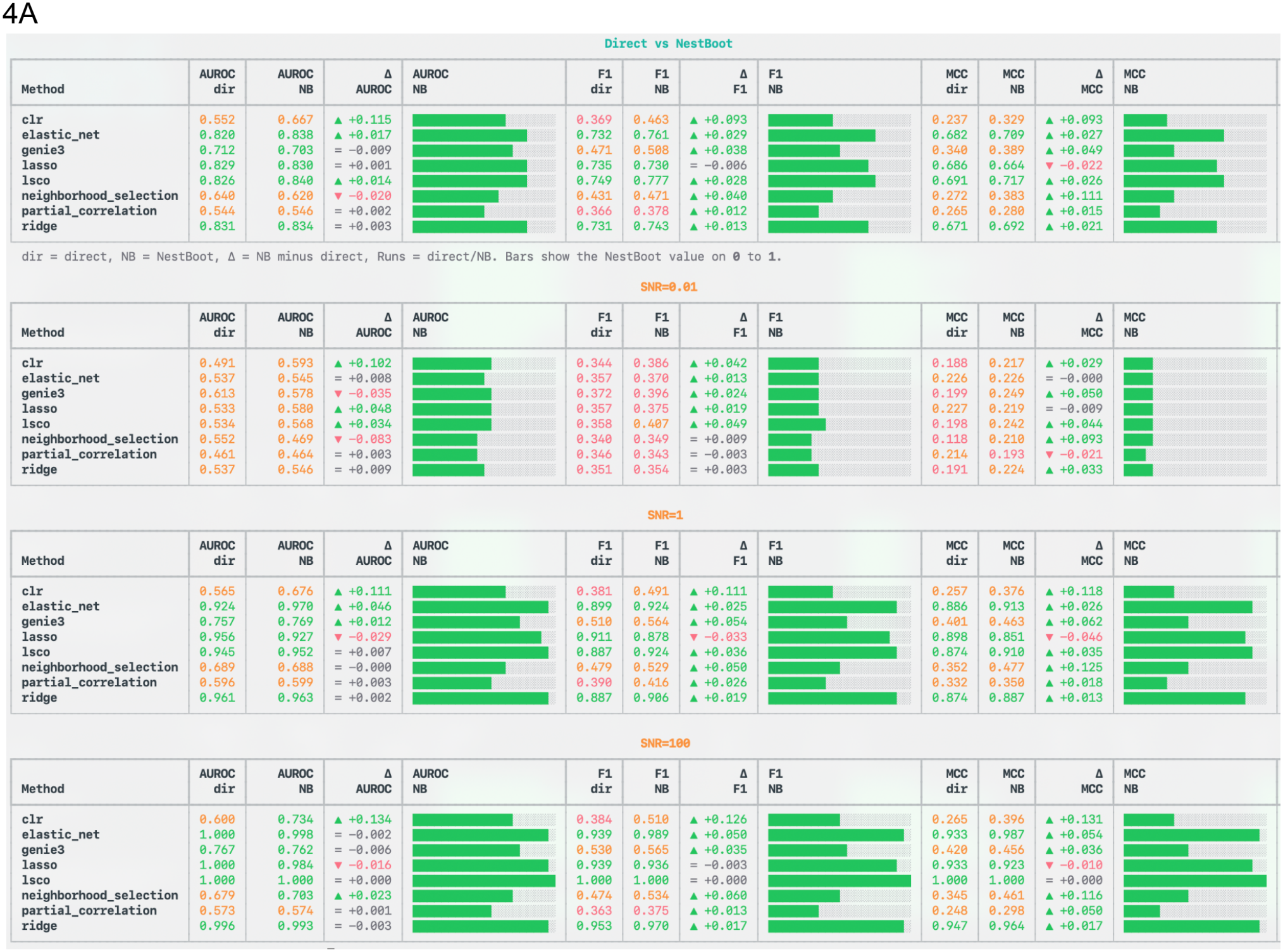
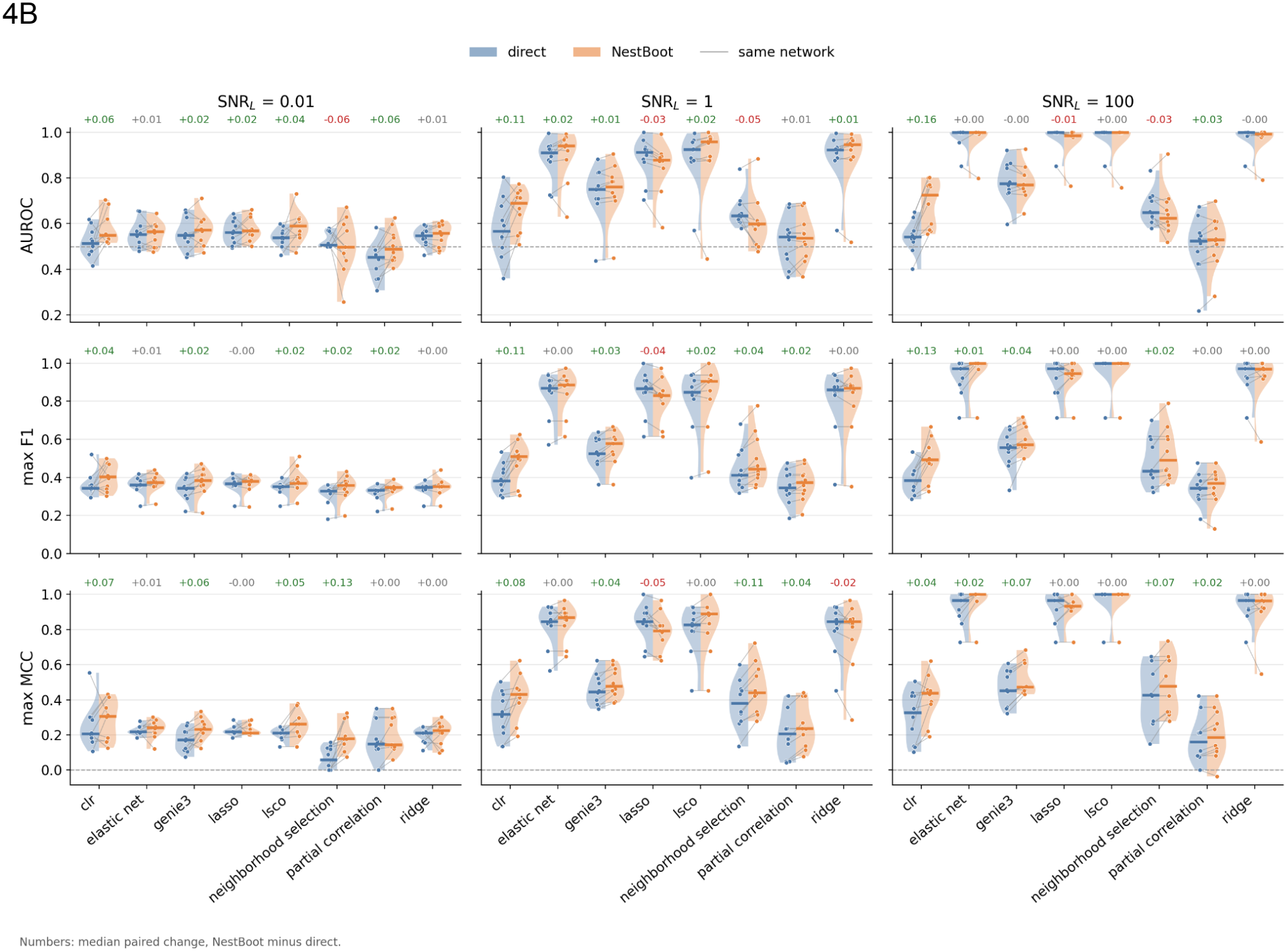
Benchmark of eight GRN inference methods with and without NestBoot at 5% FDR. Shown in A is the output of the pyGS ‘bench’ module with the tier ‘fast’ methods on data simulated by GeneSPIDER and in B the score distributions. A summary of all three SNR levels is shown at the top, with the individual SNR results below. Values in the NestBoot column are green if above 0.7. Green delta scores: NestBoot improves upon the original method. Red delta scores: NestBoot is worse than the original method. The slider visualizes the NestBoot score 0-1. Abbreviations: dir=direct, *i*.*e*. original method; NB=NestBooted method; Δ=NestBoot minus direct score.

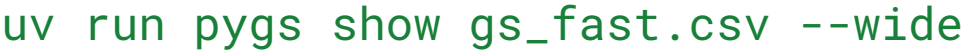

The (terminal) output is displayed in **Figure 4A**. It shows the AUROC, max F1, and max MCC metrics for original and NestBoot versions of each inference algorithm included in the “fast” tier per SNR level, as well as pooled across SNR levels at the top. Both modes display color-coded deltas between original and NestBoot versions for easy visual scanning. While NestBoot’s main application is to control FDR, by doing so it also improves performance in the majority of cases. In the very limited example run here, with tiny GRNs and few bootstraps, we already observe increases in AUROC, max F1, and MCC of 0.13. In the summary across SNR levels, all metrics improve with NestBoot except for four cases of slight decreases (≤ 0.02). Across the board, in all SNR and evaluation metrics, NestBoot is seen to benefit CLR the most. Of 72 deltas, 44 are increases, 8 are decreases and 20 are negligible. Averaged over methods, F1 and MCC improved significantly in every dataset (+0.031 ± 0.017 and +0.040 ± 0.017; Wilcoxon p = 0.004).

### 3.5 NestBoot bootstrap analysis of biological data

In this section we demonstrate how bootstrapping can be used to infer reliable GRNs from biological datasets. We use pyGS to apply NestBoot to a dataset with knockdowns of 232 genes in the chronic myelogenous leukemia cell line K562 from the ENCODE repository [19–21]. To download the data, run on the command line:

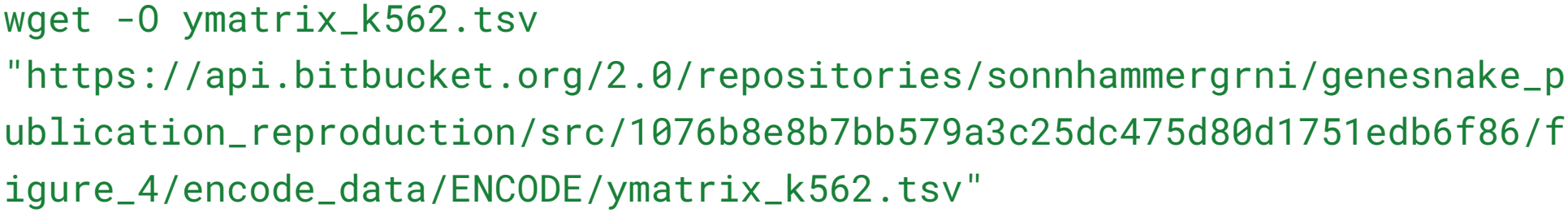

The data contains 2 replicates of each knock down. Experiments (columns) are marked with the name of the gene (rows) that was knocked down, allowing pyGS to create a perturbation matrix by matching row names with column names. To run NestBoot using lsco regression on this data, run on the command line:

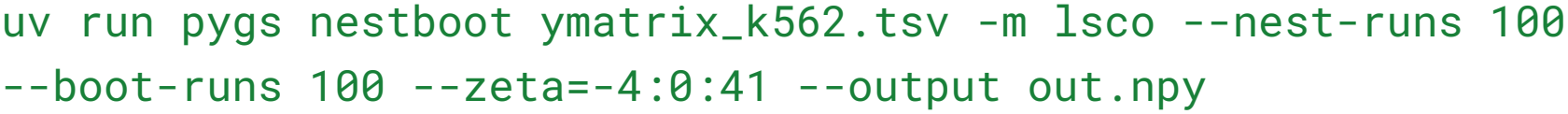

Description of options (additional to those above):

- `-m` short form flag for method(s)
- `--nest-runs --boot-runs` set the outer and inner loop counts of NestBoot.
- `--zeta` log-scaled vector of thresholds for arriving at biologically meaningful sparsity; in this case 41 values ranging from 10^-4^ to 1, each interval about 1.26x the previous.
- `--output` storage of all runs, all sparsities, all individual link TP/FP/TN/FN calculation, stored here in binary numpy format.
- `--fdr` set the wanted FDR cutoff for link inclusion

We can analyze the performance of the nestboot runs by plotting support curves by edge frequency and overlap, similar to **Figure 2**. To make such a plot for each sparsity level, run the following on the command line:

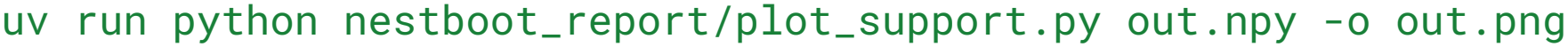

This produces a multi-panel chart with one plot per sparsity level, as well as a terminal output list with the bootstrap support that satisfies the chosen FDR level for each sparsity (zeta).

Normally the sparsest and densest levels are not useful due to too few / too many links, and here no bootstrap support may satisfy the FDR cutoff – in those cases the script will say “not FDR-controlled”. The generated plots in the PNG file then aid at picking the ‘sweet spot’ sparsity that has good separation between measured and shuffled data in terms of both overlap between outer loop runs and the link frequency distributions. An example of such a distribution plot is shown in **Figure 5**, where a bootstrap support cutoff sets the level of false links, FDR, that may be wrongly included in the inferred GRN using the relative measured and shuffled curve areas as explained in **Figure 2**. Furthermore, the two overlap curves show the fraction of links reaching a given bootstrap support in all outer runs, which gives an idea of how consistent the inferences are in both measured and shuffled data. Thus, rather than a denser network with varying levels of confidence throughout, NestBoot gives a sparser network with reliably inferred edges, each with calculated bootstrap support. Note that the FDR fixes the quality of the links, not how many there are. Zeta is the parameter that sets the network density. **Figure 5** shows the distribution plot for sparsity zeta=0.126. To extract this GRN (the links passing FDR=5%), run on the command line:

**Figure 5.**
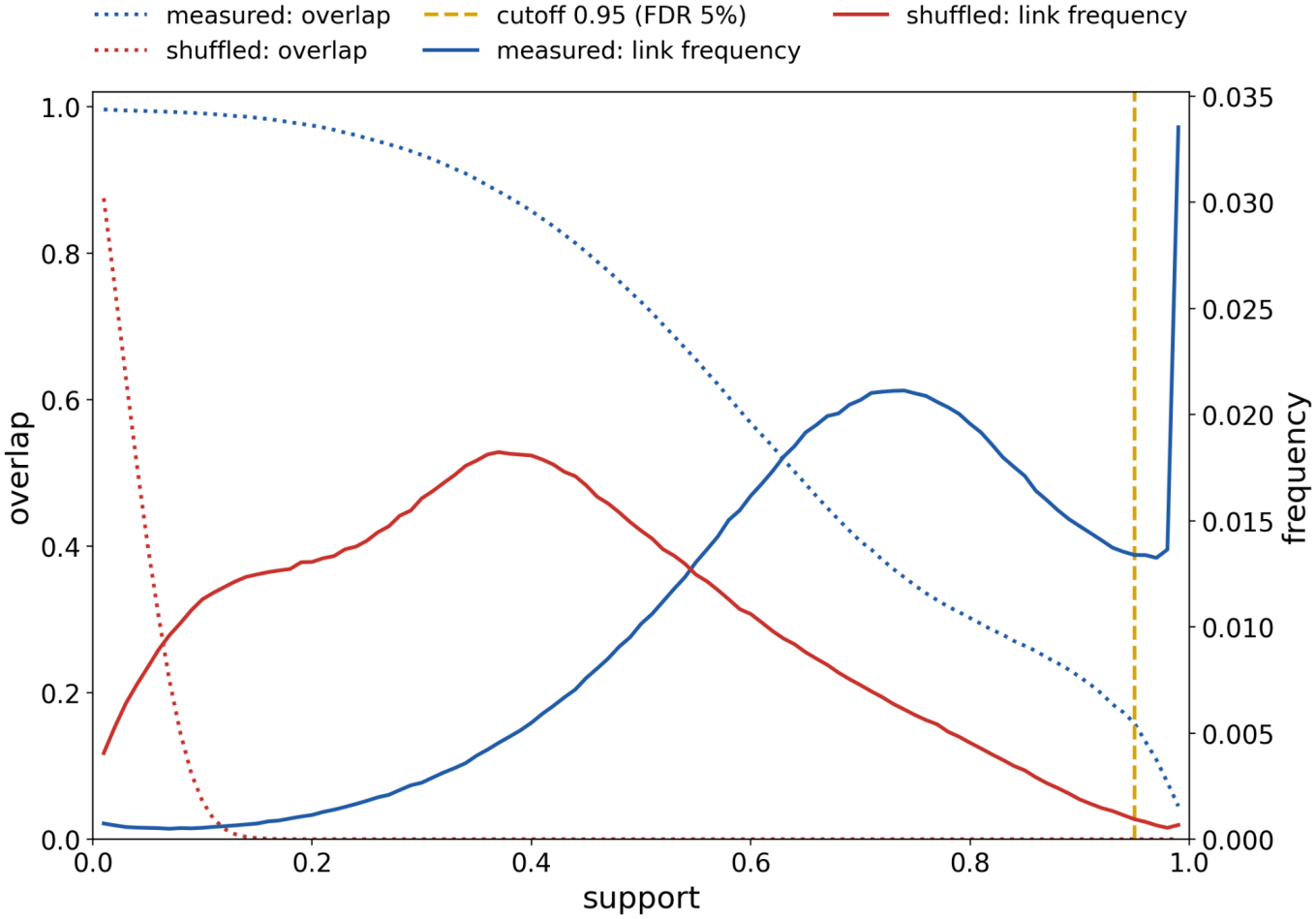
NestBoot output for the leukemia cell line K562, where 232 genes were knocked down. Shown is the link frequency and GRN overlap versus bootstrap support for the NestBoot fit at sparsity zeta = 0.126 using LSCO regression as inference method, 100 inner and 100 outer loop runs. Dotted lines, left axis: overlap between outer loop bootstrap GRNs. Solid lines, right axis: link frequency, the fraction of the 53,592 possible links in each support bin. The dashed line at 0.95 bootstrap support is where the shuffled tail area is 5% of the measured tail area, to enforce a 5% false discovery rate.

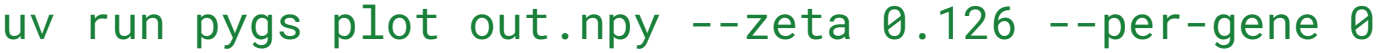

Description of options:

- `plot` pulls only node and edge lists for specified networks for plotting
- `--zeta` sparsity to return
- `--per-gene` 0 keeps the full FDR network, default is 3 links/gene.

This generates two CSV files, one with links and one with nodes for the GRN of the chosen FDR level. The links file lists for each link its sign, mean and minimum support across bootstraps. The nodes file lists for each node its out and in degree and its knockdown Z-score. The most confident links in this GRN, restricting sparsity to 3 links/gene were visualized for further analysis using the interactive network web tool Graphistry, from which a snapshot is shown in **Figure 6**.

**Figure 6.**
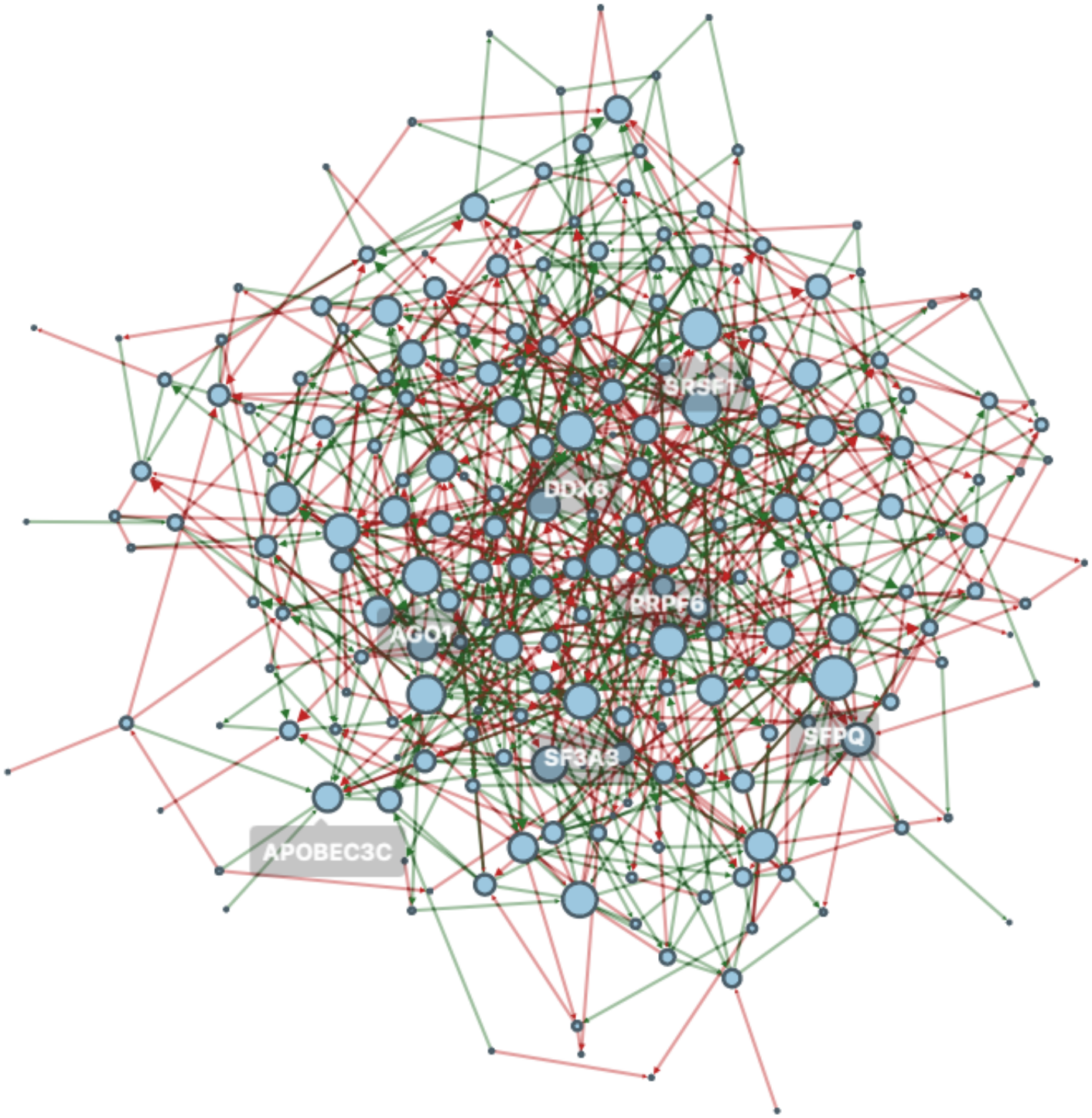
GRN of the leukemia cell line K562 NestBoot run in **Figure 5** at 5% FDR. For better visualization the full GRN was trimmed to a sparsity of 3 links per gene on average, a reduction from 1634 links to 678. An edge runs from regulator to target. Green is activation and red is repression (366 and 312 edges), defined by the majority sign across the bootstrap fits in the measured data. Mean bootstrap support is at least 0.995 (median 0.999). Arrowhead size scales with on-screen edge length; zooming in the interactive view reveals the arrowhead on every edge. Node size is proportional to out-degree. For an interactive view of the GRN visit: https://hub.graphistry.com/graph/graph.html?dataset=4379081ff4f94ac394b764c2f946225f&type=arrow&viztoken=c88adde9-9d59-48b4-943a-bb038bfd693b&usertag=a765f20c-pygraphistry-0.61.2&splashAfter=false&info=true&showLabels=True&edgeCurvature=0&edgeOpacity=1.0&pointSize=0.25&play=5000&session=0c1025ac687a4fe0a85c71d122aadf9b

## References

1. Bach FR (2008) Bolasso. In: Proceedings of the 25th international conference on Machine learning -ICML ‘08. ACM Press, New York, New York, USA

2. Wang S, Nan B, Rosset S, Zhu J (2011) Random lasso. arXiv [stat.AP]

3. Meinshausen N, Bühlmann P (2010) Stability selection. J R Stat Soc Series B Stat Methodol 72:417–473

4. Haury A-C, Mordelet F, Vera-Licona P, Vert J-P (2012) TIGRESS: Trustful Inference of Gene REgulation using Stability Selection. BMC Syst Biol 6:145

5. Li S, Hsu L, Peng J, Wang P (2013) Bootstrap Inference for Network COnstruction with an application to a breast cancer microarray study. Ann Appl Stat 7:391–417

6. Morgan D, Tjärnberg A, Nordling TEM, Sonnhammer ELL (2019) A generalized framework for controlling FDR in gene regulatory network inference. Bioinformatics 35:1026–1032

7. Lu J, Dumitrascu B, McDowell IC, et al (2021) Causal network inference from gene transcriptional time-series response to glucocorticoids. PLoS Comput Biol 17:e1008223

8. Margolin AA, Nemenman I, Basso K, et al (2006) ARACNE: an algorithm for the reconstruction of gene regulatory networks in a mammalian cellular context. BMC Bioinformatics 7 Suppl 1:S7

9. Faith JJ, Hayete B, Thaden JT, et al (2007) Large-scale mapping and validation of Escherichia coli transcriptional regulation from a compendium of expression profiles. PLoS Biol 5:e8

10. de Matos Simoes R, Emmert-Streib F (2012) Bagging statistical network inference from large-scale gene expression data. PLoS One 7:e33624

11. Prill RJ, Marbach D, Saez-Rodriguez J, et al (2010) Towards a rigorous assessment of systems biology models: the DREAM3 challenges. PLoS One 5:e9202

12. Huynh-Thu VA, Irrthum A, Wehenkel L, Geurts P (2010) Inferring regulatory networks from expression data using tree-based methods. PLoS One 5.: 10.1371/journal.pone.0012776

13. Guo S, Jiang Q, Chen L, Guo D (2016) Gene regulatory network inference using PLS-based methods. BMC Bioinformatics 17:545

14. Glass K, Huttenhower C, Quackenbush J, Yuan G-C (2013) Passing messages between biological networks to refine predicted interactions. PLoS One 8:e64832

15. Filosi M, Visintainer R, Riccadonna S, et al (2014) Stability indicators in network reconstruction. PLoS One 9:e89815

16. Gardner TS, di Bernardo D, Lorenz D, Collins JJ (2003) Inferring genetic networks and identifying compound mode of action via expression profiling. Science 301:102–105

17. Julius A, Zavlanos M, Boyd S, Pappas GJ (2009) Genetic network identification using convex programming. IET Syst Biol 3:155–166

18. Seçilmiş D, Hillerton T, Tjärnberg A, et al (2022) Knowledge of the perturbation design is essential for accurate gene regulatory network inference. Sci Rep 12:16531

19. ENCODE Project Consortium (2012) An integrated encyclopedia of DNA elements in the human genome. Nature 489:57–74

20. Hillerton T, Björk A, Lundqvist N, et al (2026) GeneSNAKE: A Python package for simulation of gene regulatory networks and perturbation-induced expression data. Bioinform Adv. 10.1093/bioadv/vbag039

21. Van Nostrand EL, Freese P, Pratt GA, et al (2020) A large-scale binding and functional map of human RNA-binding proteins. Nature 583:711–719

